# "Genética a las Aulas": A University-Based Genetics Outreach Program for Schools and Teachers in Uruguay

**DOI:** 10.64898/2026.12.02.770761

**Authors:** Silvana Pereyra, Mónica Cappetta

## Abstract

Hands-on science outreach in Latin America rarely reaches schools outside major cities, and when it does, the experience usually ends with the attending students. Genética a las Aulas (GaA), based at the Genetics Unit of Facultad de Medicina, Universidad de la República (Uruguay), was built around a different premise: working with teachers is at least as important as working with their students. Between 2018 and April 2026 the program ran 61 workshops with 1,646 participants in six Uruguayan departments, designed for primary students, secondary students, and pre- and in-service teachers.

Since 2024, nine teacher workshops have recorded 264 attendances. All relied on authentic laboratory techniques, mainly DNA extraction and gel electrophoresis. Post-workshop surveys of teachers by the program (n = 65) and by Ceibal’s independent institutional evaluation (n = 120) showed high satisfaction; 86% and 92%, respectively, intended to bring the activities into their classrooms. In a preliminary follow-up survey (n = 39; response rate 30%), 28% of respondents had implemented the practical activity and another 49% planned to do so, direct evidence of a cascade effect beyond the program’s immediate reach. We describe the program’s design principles, institutional partnerships, the ‘train the trainer’ model that extends reach without proportional team growth, and lessons for similar programs in the region.

## Introduction

There is a wide gap between what happens in a university genetics laboratory and what students see in a school biology class. In Uruguay, as in most of the region, this is not only a matter of equipment, though the differences in equipment are real. The deeper problem is that genetics is rarely discussed in school as something dynamic: as work that scientists are actually doing, in the country, with questions relevant to students’ community, culture and ancestry. A 2022 report by the Grupo Interacadémico ANCiU/ANIU/ANM described the situation plainly: science in Uruguayan schools is seldom experienced as current or dynamic, and meaningful engagement with scientific methods is largely confined to a handful of specialized institutions (Grupo interacadémico ANCiU, ANIU, ANM, 2022).

University outreach tries to address that problem. Hands-on laboratory work combined with conceptual framing has been shown to support student understanding of biological concepts and the development of scientific reasoning (Halme et al., 2006). Direct contact with working scientists can also shift students’ assumptions about who scientists are, while increasing the visibility of women in science (Laursen et al., 2007). A recent systematic review of 86 published studies on science outreach in educational settings found that hands-on experimentation is the dominant pedagogical approach reported in the literature, with university-based providers most commonly targeting secondary school students, a profile that closely matches *Genética a las Aulas*’s core design (Guarrella et al., 2025).

Genetics is well suited for this kind of work. It connects to things people already think about (e.g. heredity, health, ancestry, food) and can be approached at very different technical levels, from kitchen-table DNA extraction to Polymerase Chain Reaction (PCR)-based genotyping, which makes it adaptable across age groups and resource settings. It also brings its own teaching difficulties.

Deterministic misconceptions are common: students and the general public tend to treat genes as direct causes of traits and to underestimate the role of environment and gene-gene interactions (Aivelo & Uitto, 2021; dos Santos et al., 2012). School textbooks often reinforce rather than correct these views (dos Santos et al., 2012). These difficulties are not confined to any single national context. A recent review of research on secondary school genetics education in Latin America identified a persistent cluster of obstacles, including the abstract nature of genetic concepts, a heavy reliance on classical Mendelian framing, and the challenge of moving between macroscopic and molecular scales (Hinestrosa & Castillo, 2022). This closely mirrors what GaA encounters in Uruguayan classrooms. Importantly, these tendencies are not limited to students: a cross-national survey of biology teachers across 23 countries found that even trained educators commonly hold oversimplified deterministic views of the relationship between genes and traits (Castéra & Clément, 2014). This finding reinforces the case for working with teachers directly, rather than treating them as already-equipped intermediaries. Outreach programs that use hands-on activities with observable phenotypic variation have the potential to make gene-environment relationships tangible in ways that classroom instruction alone rarely achieves.

*Genética a las Aulas* (GaA; Bringing Genetics into the Classroom) operates within the Genetics Unit of Facultad de Medicina at Universidad de la República (UdelaR), Uruguay’s main public university. UdelaR has a long-standing institutional commitment to community engagement as a core mission alongside teaching and research, with an explicit framework supporting researchers who conduct this work.

Uruguay’s school system consists of public primary schools (ages 6–11) and secondary schools (ages 12–17), administered by the National Public Education Administration (ANEP). Secondary education is split into a lower cycle (grades 7–9) and an upper cycle (grades 10–12). Biology runs through secondary school and genetics appears formally in the upper cycle, but the subject is rarely taught with any laboratory component at this level, and exposure to molecular techniques is essentially absent outside a few specific cases.

Teacher training falls under the Teacher Training Council, with a distributed network of teacher education institutions (Teacher Education Institutions and Regional Teacher Training Centers) across the country. For an outreach program, in-service and pre-service teachers are a strategically important audience: a single teacher who incorporates hands-on genetics into regular practice can reach dozens of student cohorts over a career.

Researchers from the Genetics Unit began running hands-on activities for visiting school groups during Uruguay’s national Science and Technology Week. The response, both from students and teachers, made clear there was demand for something more sustained. Initial activities began in 2018, while the program was formally established in 2023, as we received endorsement from Facultad de Medicina and also from ANEP authorities.

The team brings together faculty researchers, doctoral and postdoctoral scientists, and undergraduate students from Facultad de Ciencias and Facultad de Medicina. The multi-level structure is intentional: it makes delivery at scale feasible while functioning as a mentoring space, with junior team members gaining direct experience in science communication, pedagogy, and the organizational demands of running outreach work. This dual function (delivery vehicle and training ground) is consistent with evidence that participation in outreach generates measurable gains in science communication skills and pedagogical confidence among graduate students and early-career researchers (Clark et al., 2016; Laursen et al., 2007). Over the program’s history, more than 10 undergraduate and postgraduate students have contributed to workshop delivery, and team turnover has not compromised continuity across years. Consistent with findings from comparable programs (Clark et al., 2016), this structure also functions as a science communication training pipeline, which is itself a program output, though we have not yet evaluated this outcome formally.

This program description presents Genética a las Aulas (GaA; *Bringing Genetics into the Classroom* in English), a science outreach program developed at the Genetics Unit of Facultad de Medicina, Universidad de la República, Uruguay. We describe the program’s design, its implementation between 2018 and 2026, and preliminary evaluation data drawn from post-workshop surveys and a follow-up survey carried out in April 2026. Our aim is to make the program’s structure, partnerships, and adaptive choices available to other research groups working in similar institutional, logistical, and resource contexts, particularly in Latin America.

## Methods

### Program Design Principles

Several principles shape the pedagogical approach of GaA. Workshops begin with observable, relatable traits before moving to molecular explanations. Observable or detectable traits (eye color, earlobes, lactose tolerance) turn out to be a more useful entry point than starting with abstract molecular description.

We aim for full participant engagement. Every workshop is designed so that all participants, not just a few volunteers, actively manipulate materials. This is a deliberate investment in inquiry-based learning that shapes decisions about group size, materials, and timing.

Socioscientific contextualization is important: workshop activities are linked explicitly to applications in health and ancestry. The goal is not simply to make genetics feel relevant, but to show that science is embedded in the decisions people make in their lives, not isolated from social questions. For many participants, the discovery that genetic research is being done in Uruguay, by researchers at their own national public university, turns out to be a meaningful part of the experience.

### Workshop Portfolio

The workshop portfolio is organized by target audience across three levels (Table 1). The strawberry DNA extraction workshop uses only common household materials (detergent, salt, ethanol, and a strainer) to make DNA from strawberry tissue visible to the naked eye. What gives this activity its value is not technical complexity but versatility: participants get to see a tangible, physical molecule that until then they had only heard described. The same activity has been adapted for in-service and pre-service teachers as a low-cost, replicable demonstration. Adjusted for audience, it can support a conversation about cell structure, extraction chemistry, or the logic of molecular biology. With primary school children, the entry point shifts entirely: the extraction becomes a vehicle for discussing what an experiment is, what a protocol does, and why scientists follow steps in a fixed order, which makes it genuinely cross-level.

**Table 1.** Workshop portfolio by target audience.

| **Workshop** | **Core concept** | **Hands-on activity** | **Typical group size / duration** |
|---|---|---|---|
| **PRIMARY SCHOOL (ages 6–11)** |  |  |  |
| Strawberry DNA Extraction | DNA is present in all living cells | Extraction with household materials | 30 students / 1 hour |
| **SECONDARY SCHOOL (ages 12–17)** |  |  |  |
| Strawberry DNA Extraction | DNA is present in all living cells | Extraction with household materials | 25 students / 1 hour |
| Electrophoresis: genetic variants | Restriction Fragment Length Polymorphism (RFLP), restriction enzymes, genotype-phenotype relationships | Gel electrophoresis on researcher-prepared samples | 25 students / 2 hours |
| How to analyze your DNA | DNA analysis in research settings | Laboratory visit with micro-internships (ANEP-PEDECIBA program) | 6 students / two visits of 4-hours each |
| **TEACHERS (in-service & pre-service)** |  |  |  |
| Strawberry DNA Extraction | DNA extraction methods. Hands-on molecular techniques; connections to curriculum | Extraction with household materials. Pedagogical discussion. | 30 teachers / 1 hour |
| Electrophoresis: genetic variants | RFLP, restriction enzymes, genotype-phenotype relationships. Hands-on molecular techniques; connections to curriculum | Gel electrophoresis on researcher-prepared samples. Pedagogical discussion. | 30 teachers / 1.5 hours |

The electrophoresis workshop is the most technically demanding offering. Participants run gel electrophoresis on pre-prepared DNA samples to determine genotypes for the −13910 C>T variant upstream of the lactase gene (*LCT*), located in a regulatory region within *MCM6*, associated with lactase persistence/non-persistence. The activity ties a laboratory procedure directly to a phenotypic trait that participants may recognize from their own experience. Students work in groups of up to six, each group running the experiment under researcher supervision, with pre- and post-activity discussion of experimental design, interpretation of results, and how analogous methods are used in medical diagnostics. The logistical demands of this workshop extend beyond the protocol itself. Laboratory supplies and equipment travel with the team to teacher education institutions across Uruguay so that participants can run a molecular-level technique without any on-site infrastructure.

The micro-internship format, run through a joint ANEP and PEDECIBA (Uruguayan postgraduate research program) program, operates on a different logic. Upper secondary students visit the laboratory for a short, concentrated immersion that combines observation of ongoing research with guided hands-on work. Participant numbers are necessarily smaller, as the laboratory setting imposes a spatial limitation. However, the timing is strategically significant: participants are typically in the final years of secondary school, at a stage when many are actively considering their academic and career paths. A hands-on encounter with a working genetics laboratory at this juncture carries different weight than the same experience would at an earlier age. This workshop functions less as a broad-reach activity and more as a targeted intervention for students with emerging interest in science.

### Delivery Modalities and Institutional Partnerships

GaA workshops have been delivered through several institutional channels. Rather than insist on a single delivery model, the program looks for ways to insert itself into structures and events that already exist. The choice of delivery modality has been one of the most consequential design decisions for the program’s reach and replicability.

Direct school visits bring the GaA team and portable equipment to schools. This requires the most logistical effort but allows the program to reach schools with no natural connection to the university.

The partnership with Plan Ceibal, Uruguay’s national educational technology agency, has allowed delivery at a different scale. Regional STEM fairs and summer school events organized by Ceibal provide ready-made teacher audiences and an infrastructure the program could not reproduce on its own. For programs considering replication, this is the single most important strategic insight from our experience: look for existing institutional events that already gather the target audience, rather than building parallel structures.

The ANEP-PEDECIBA micro-internships program places upper secondary school students in university laboratories for short, intensive visits. GaA fits into this structure as a way of working with students who have already shown interest in scientific careers.

During the COVID-19 pandemic in 2020, activities were adapted for synchronous online delivery, a modality that required substantial redesign but allowed the program to continue during a period when in-person work was not possible.

### Evaluation Design and Data Sources

Evaluation data were collected in two phases and cover in-service and pre-service teachers only. No systematic data collection was in place for student workshops during the period described, which we identify as a priority for future assessment.

Post-workshop surveys were delivered through Google Forms (Supplementary Material 1). For the 2024 Ceibal STEM fairs in Maldonado and Canelones, the survey link was sent to attendees several weeks after the events, and 15 responses were received from 111 workshop attendances (14%). At the 2025 Ceibal STEM fairs event in Minas, teachers completed the survey on the day of the workshop, and 50 responses were received from 77 attendances (65%). The survey was not administered at the 2025 Ceibal STEM workshop or at the two 2026 workshops. Across the events where it was administered, the response rate was 35% (65/188). Items combined 5-point Likert scales, multiple-choice questions, and open-ended responses. Surveys were administered in Spanish, and the participant quotations reproduced in the Results section were translated into English by the authors.

Ceibal also administered its own institutional satisfaction survey at the 2024 and 2026 events. This instrument was not designed by the program team and differs from ours; its results are reported separately. In 2024 the Ceibal survey was completed for 106 of 111 workshop attendances (95%); in 2026, one Ceibal workshop was held, and 14 of 16 attendees responded (88%). Ceibal did not survey the 2025 events, for which only the program’s own survey is available. Teacher counts are workshop attendances; at each fair, many participants attended both workshops. The second 2026 teacher workshop was held at Facultad de Medicina, for 20 pre-service teachers from the Regional Teacher Training Center in Florida, who travelled to Montevideo to carry out the electrophoresis practical; no survey was administered on that occasion.

The second phase was a follow-up survey (Supplementary Material 2) designed specifically to address the gap between stated intention and actual implementation, carried out between April and May 2026. The survey was sent to teachers who had attended the 2024 Ceibal STEM fairs in Maldonado and Canelones and one of the 2025 Ceibal STEM events in Lavalleja (152 workshop attendances, corresponding to 128 individual teachers). Teachers were invited to the follow-up survey using the contact details they had provided at event registration; responses to the follow-up survey were anonymous. Thirty-nine responses were received (39/128, response rate = 30%). The instrument had 14 items organized in five sections, with conditional logic that adapted questions according to whether the respondent had implemented the activity, intended to, or did not plan to.

No paired pre-post knowledge data are available for any phase. We do not present results as learning gains, and the section that follows should not be read as evidence of program impact in any rigorous causal sense.

### Ethics statement

The data reported here were collected as part of routine, anonymous program evaluation. Survey responses contained no personal identifiers or sensitive data, participation was voluntary, and respondents were informed that their answers would be used to evaluate and report on the program. According to the assessment by the Ethics Committee of the Facultad de Medicina de la Universidad de la República, the activity did not constitute human-subjects research requiring institutional review board approval and was treated as exempt.

## Results

### Activity Overview, 2018–2026

Between 2018 and April 2026, GaA delivered 61 workshops reaching 1,646 participants across six departments of Uruguay (Montevideo, Canelones, Colonia, Maldonado, Lavalleja, Río Negro). Annual distribution is given in Table 2.

**Table 2.** Annual distribution of workshops and participants, 2018–2026.

| **Year** | **Teacher workshops (n)** | **Teachers (n)** | **Student workshops (n)** | **Students / public (n)** | **Total workshops (n)** | **Total participants (n)** |
|---|---|---|---|---|---|---|
| 2018 | 0 | 0 | 3 | 101 | 3 | 101 |
| 2019 | 0 | 0 | 5 | 130 | 5 | 130 |
| 2020 | 0 | 0 | 2 | 90† | 2 | 90 |
| 2021 | 0 | 0 | 3 | 55 | 3 | 55 |
| 2022 | 0 | 0 | 3 | 75 | 3 | 75 |
| 2023 | 0 | 0 | 11 | 174 | 11 | 174 |
| 2024 | 4 | 111 | 14 | 387 | 18 | 498 |
| 2025 | 3 | 117 | 6 | 170 | 9 | 287 |
| 2026* | 2 | 36 | 5 | 200 | 7 | 236 |
| Total | 9 | 264 | 52 | 1,382 | 61 | 1,646 |

\*2026 data through April.
†Virtual workshops for the general public (COVID-19 adaptation).

The biggest jump occurred between 2023 and 2024, when participant numbers more than doubled from 174 to 498. Formal endorsement by Facultad de Medicina and ANEP, combined with the Ceibal partnership, drove most of this expansion. Both developments worked through the same mechanism: inserting the program into institutional structures that already existed rather than building parallel capacity, which meant that reach scaled without requiring proportional growth in the team. Geographic expansion followed: from an initial base in Montevideo, the program extended to Río Negro, Colonia, Maldonado, Canelones, and Lavalleja, reaching schools that vary considerably in urbanization, socioeconomic profile, and proximity to university infrastructure.

The audience composition also shifted. In the early years, workshops focused mainly on upper secondary school students. From 2024 onwards, primary school students and teachers (both in-service and pre-service) became major audience segments. This reflects a deliberate move toward a “train the trainer” model: building teacher capacity as a way of multiplying reach beyond what the team can deliver in person.

Between then and April 2026 the program delivered nine workshops for in-service and pre-service teachers, with 264 attendances (Table 2). Student workshops continued in parallel due to high demand and institutional programs in place. The annual volume of activity is modest, and it reflects the conditions under which GaA operates. The program has no dedicated funding for personnel, workshops are delivered by researchers and students alongside their regular duties, and the requirement that every participant handle materials keeps groups at about 25-30 people. The electrophoresis workshop adds the logistics of transporting equipment to each venue.

### Preliminary Evaluation Data

The data presented here are preliminary and should be read in that spirit. Our purpose is not to make causal claims about program effectiveness but to share what we have learned about participant response, perceived value, and classroom implementation, the last of these through a follow-up survey.

#### Workshop Satisfaction and Perceived Relevance

Workshop satisfaction was high. Among teacher participants, 14 of 15 (93%) in 2024 and 47 of 50 (94%) in 2025 gave the maximum rating of 5 out of 5.

Teachers also found the content relevant to what they actually teach. Across both Ceibal STEM cohorts, in the program’s survey (2024 and 2025, *n* = 65), 94% (61/65) found the content aligned with their curriculum (75% completely, 18% in part). Two respondents indicated little or no fit; two additional respondents did not answer this item. These numbers are notable given that participants came from a range of disciplines and educational levels.

Ceibal’s independent evaluation of the 2024 and 2026 workshops yielded consistent results. In 2024, 98 of 106 evaluations (92%) indicated that the respondent would include the workshop activity in their own teaching practice; 61 answered “definitely yes” and 37 “probably yes”. By workshop, the proportion ranged from 84% to 100%, and the lowest value corresponded to the electrophoresis workshop in Maldonado. Respondents also rated how closely the activities matched the materials presented, with a mean score of 4.78 on a 5-point scale. The 2026 evaluation of the genetic variants workshop reported 93% overall satisfaction; 86% of respondents stated that the session had exceeded their expectations, and all agreed that the content was pertinent, the methodology appropriate and the activity useful for their work.

#### Teacher Confidence and Stated Intentions

One outcome we particularly wanted to examine was whether workshops shifted teachers’ confidence in addressing genetics in their own classrooms. Across 2024 and 2025 (*n* = 65), 60 teacher respondents (92%) reported feeling somewhat or much more prepared to address genetics in their own classrooms. Most teachers also expressed concrete intentions to bring workshop content into their practice: 56 (86%) indicated intentions to implement the activities. In both cohorts, nearly all participants expressed confidence or thought it likely that hands-on activities of this type would motivate their students toward science (62 of 65, 95%).

#### From Intention to Practice: Follow-up Survey on Classroom Implementation

The most consistent limitation of our prior survey work was that we could measure intention but not behavior. Teachers leaving a workshop reliably reported plans to bring the activity into their classrooms; we had no systematic way of finding out whether they had. The follow-up survey carried out between April and May 2026 was designed to address that gap. Results below are based on 39 responses (response rate 30%) and should be read as preliminary and indicative rather than representative.

##### Implementation status

Of 39 respondents, 11 (28%) had implemented the practical activity with their students: 8 reporting that they had adapted it, and 3 that they had implemented it without modification. A further 19 (49%) had not yet implemented but reported concrete plans to do so. Eight (21%) had used the conceptual content of the workshop without running the practical activity. One (3%) had neither implemented nor planned to. Implementation timing varied: some teachers ran the activity within weeks, others several months later, in line with curricular windows.

##### Cascade reach

The 11 teachers who implemented the practical activity reported reaching, between them, an estimated 83-342 additional students, and likely more given the response rate: 8 reported "fewer than 25" students each, and 3 reported "25-50." This is the first quantitative indication of the multiplier effect that had until now only been hypothesized, and it most likely underestimates the total, given the response rate.

##### Confidence sustained over time

Thirty-one of 39 respondents (79%) reported feeling more secure teaching genetics and molecular biology even months after the workshop. Of them, 18 reported feeling "a little more secure" and 13 "much more secure." Six reported no change, and 2 indicated they had always felt confident in this area. The persistence of this self-reported effect, while not equivalent to a measured change in teaching practice, is consistent with what we had observed immediately post-workshop.

##### Impact on student interest

Respondents were asked to rate how strongly they believed activities of this type affect student interest in science (scale of 1–5). Thirty-six of 39 (92%) gave a rating of 4 or 5, with 26 (67%) choosing the maximum score of 5.

##### Barriers to implementation

The most cited obstacles were a perceived mismatch between the activity content and the level of the teacher’s students (cited by 12 respondents) and curricular time pressure (11 respondents). Lack of materials and reagents was cited by 7. Seven respondents reported no obstacles. These findings are consistent with what teachers had told us informally for years and help quantify the relative weight of each barrier. That is, the level-fit problem is somewhat more prevalent than time constraints, which inverts the ordering we had assumed.

##### Word-of-mouth recommendation

Thirty-one of 39 respondents (79%) reported having recommended the workshop to a colleague; a further 6 said they had not had the opportunity but would. Only 2 had not recommended it. This documents an organic diffusion channel not previously captured in our evaluation.

##### A dissenting case

One teacher of upper secondary education reported that the electrophoresis workshop content "does not adjust to the level" of her students and that she did not plan to implement any of the activities. We include this case because it is informative: the same activity that a 7th-grade teacher described as too abstract was described by an upper-secondary teacher as not well adjusted to her group. Perceived fit is not a simple function of student age but of specific institutional and group contexts. This is a design tension the program is now addressing through level-specific adaptation guides rather than a single off-the-shelf activity.

#### Qualitative Evidence

The quantitative data above are complemented by open-ended responses that help explain the mechanisms behind reported barriers and enablers. Open-ended responses gave a fuller picture of what the workshops actually do for teachers. A recurrent theme was demystification: participants described seeing laboratory techniques become accessible in a way they had not anticipated. One teacher put it directly: "Seeing DNA extracted right in front of you is incredible, as something usually shown only in videos becomes real in the classroom." Another emphasized replicability: "I can teach this activity because it is simple. It’s very interesting and I can bring it to my students." A third theme was interdisciplinary connection: one participant reported that the workshop had "opened new possibilities for interdisciplinary projects with colleagues in Biology and Chemistry."

Follow-up responses added a different texture. Among teachers who had run the activity, the simplification of materials and clarity of the protocol were frequently cited as enabling factors. One noted that any household cup or spatula could substitute for standard lab equipment, which made implementation possible even where laboratory materials were insufficient for all groups. A teacher who had run the activity at a residential care setting for minors (outside a formal school setting) described how students who rarely participated became very engaged with the topic and mentioned connections to their own lives and families. Another reported that students kept talking about the activity outside of class. Even teachers who could not run the practical themselves reported using photos and conceptual material from the workshop when teaching about DNA, mutations, allergies, and food intolerances, which suggests that even partial uptake has classroom value.

Asked what they would need to implement more frequently or in greater depth, the most common responses were curricular time, materials, and institutional support. The most common improvement suggestion was simply more workshops. Demand consistently exceeds what the program can supply, which is itself evidence of perceived value and consistent with the 79% of follow-up respondents who reported recommending the workshop to a colleague.

## Discussion

Eight years on, GaA offers some observations that may be useful to research teams designing similar programs in resource-constrained settings, particularly in Latin America. We present them as design choices rather than research findings, given the preliminary nature of our evaluation data.

The multi-audience architecture distinguishes GaA from most programs described in the literature, which typically target a single group: secondary school students or teachers, rarely both (Clark et al., 2016; Laursen et al., 2007). One notable exception is the Teaching the Genome Generation (TtGG) program at The Jackson Laboratory, which centers teacher professional development and has reported high rates of classroom implementation of molecular genetics and bioethics content across three academic years (LaRue et al., 2018). GaA shares with this model the emphasis on equipping teachers rather than bypassing them, though it operates under substantially different resource and institutional conditions and without the modular kit infrastructure that TtGG relies on.

GaA was designed to operate across three levels simultaneously. By running separate workshop tracks for primary students, secondary students, and teachers simultaneously, GaA produces effects at multiple levels of the educational system. The follow-up survey gives the first quantitative support for the multiplier idea: 11 teachers in our sample reported reaching up to approximately 340 students between them. Although these numbers are preliminary (the sample is not representative with a 30% response rate) they begin to convert what had been a design assumption into something measurable. Programs in similar contexts may want to build a follow-up component into the original design from the start; retrospective contact with workshop attendees is logistically harder.

Scaling through institutional embedding has been the most consequential structural decision. The Ceibal partnership allowed the program to reach 111 in-service and pre-service teachers in 2024 and 117 in early 2025 through a logistics structure that already existed, without proportional expansion of the core team: participant numbers grew from 101 in 2018 to 498 in 2024 while the team remained essentially the same. The mechanism was institutional leverage: inserting the program into events and infrastructures already in place rather than building parallel capacity. Equivalent structures exist in most Latin American countries (national STEM programs, teacher professional development networks, ministry-organized fairs), and this is probably the most generalizable element of our model. Asking teachers to come to the university is a much higher activation barrier than bringing activities to events they already attend.

The consistent centrality of hands-on laboratory experience is worth restating. Across teacher groups, direct manipulation of materials and using laboratory equipment were the most positively evaluated elements, which is consistent with an established literature on inquiry-based science learning (Braund & Reiss, 2006; Halme et al., 2006). Participants found the experience of doing, instead of watching or reading, to be what made the difference. Programs that compromise on this in favor of demonstration formats are likely forgoing the mechanism through which this learning effect operates.

Designing for adaptability rather than uniformity addresses a tension the dissenting case makes vivid: the same activity can be described as too abstract by a lower-secondary teacher and as not well adjusted by an upper-secondary teacher in a different institutional context. A set of level-specific adaptation guides, rather than a single off-the-shelf activity, is a design response that other programs may want to anticipate from the start rather than build in retrospectively. The follow-up survey reinforces this: perceived content-level fit was the most frequently cited barrier (12 respondents), slightly ahead of curricular time constraints (11). This is an ordering that inverts what we had assumed from informal feedback alone.

The current evaluation has several limitations. The follow-up sample (39 of 128 invited teachers; response rate = 30%) leaves room for non-response bias. Teachers who did not implement may also have been less likely to respond, in which case our 28% implementation rate is an upper bound. Response rates to our own post-workshop survey depended on timing: 14% in 2024, when the link was sent several weeks after the fairs, and 65% in 2025, when teachers completed it on the day of the workshop (35% overall). Ceibal’s institutional survey, which reached a 95% response rate in 2024, offers partial reassurance on this point: its rate of stated intention to incorporate the activity (92%) is close to the 86% recorded by our own instrument. The absence of paired pre-post knowledge assessments means we cannot quantify learning gains. Teacher participants at Ceibal STEM events are not representative of Uruguayan teachers more broadly: by definition, they attend STEM-focused professional development, which implies prior motivation that may not generalize. We have no evaluation data for primary nor secondary school student workshops, despite them being a major audience segment from 2024 onwards. This evaluation gap is not unique to GaA. The same systematic review noted that measuring the impact of outreach on subsequent teacher practice remains an underdeveloped area in the field (Guarrella et al., 2025). The follow-up survey described here is a direct response to that gap, and one of the few quantitative attempts in the Latin American context to distinguish stated intention from actual implementation.

The program’s geographic expansion has an equity dimension worth naming. Reaching schools in Colonia, Maldonado, Canelones, Rio Negro and Lavalleja means that proximity to a research university is no longer a precondition for the kind of access GaA offers. Continued expansion to departments with even more limited research infrastructure remains a priority.

The program description we have laid out here reflects where GaA currently stands. Several pieces remain to be developed if the program is to mature into one whose effects can be measured rigorously, and if the lessons we have drawn are to be tested rather than asserted.

The most pressing gap in the current evaluation is the absence of pre-post knowledge measurement. Designing and implementing paired instruments is the next methodological priority, and will require deciding on appropriate formats across the three audience levels the program serves. Alongside this, we intend to sustain the follow-up survey methodology beyond this first round. It is relevant to track implementation rates across cohorts over time and improve response rates through structured reminders and, where feasible, incentives.

On the design side, the two barriers most consistently identified by teachers (curricular time pressure and perceived content-level fit) point to a concrete deliverable: level-specific adaptation guides that give teachers a realistic path to implementation within their actual constraints. These would be accompanied by freely available teacher guides and digital resources formatted for compatibility with the Plan Ceibal platform, with formal publication as open-access materials (Recursos Educativos Abiertos, REAs).

The longer-term structural priority is expansion to teacher training institutions (Teacher Education Institution and Regional Teacher Training Center) with the goal of integrating GaA workshops into formal pre-service teacher education. Reaching teachers before they enter the classroom, rather than after, is the logical extension of the cascade logic that has shaped the program from the start.

These developments will require resources the program has so far operated without. GaA has produced the results described here despite the absence of sustained public or private funding. Reach has expanded without a proportional increase in human resources. What the program has achieved under these constraints strengthens the case for investment rather than weakening it: with funding to support additional personnel, the results would be greater still.

This account is intended as a contribution to the growing literature on genetics education outreach in Latin America, in the hope that the design choices, partnerships, and adaptive responses described here prove useful to research teams navigating similar institutional, logistical, and resource constraints.

## Acknowledgments

The authors wish to thank Extensión UdelaR, Plan Ceibal, the ANEP-PEDECIBA micro-internships program, all participating educational institutions, and the undergraduate and postgraduate students and researchers who contributed to workshop delivery. We are grateful to Plan Ceibal for hosting the program at its STEM fairs and summer school events, for organizing participant registration, and for sharing the results of its institutional satisfaction surveys. We also thank the teachers who took the time to respond to the April-May 2026 follow-up survey.

## Data availability

The survey instruments are provided as Supplementary Material. The de-identified post-workshop and follow-up survey datasets are available from the corresponding author on request.

## Supplementary Material

**Supplementary Material 1.** Post-workshop evaluation questionnaire administered to in-service and pre-service teachers immediately following participation in a ‘Genética a las Aulas’ workshop.

**Supplementary Material 2.** Follow-up questionnaire administered to teachers who had previously attended a Genética a las Aulas workshop (April-May 2026).

