## Supplemental Material 1 for ""Genética a las Aulas": A University-Based Genetics Outreach Program for Schools and Teachers in Uruguay"

**Supplementary Material 1.** Post-workshop evaluation questionnaire administered to in-service and pre-service teachers immediately following participation in a ‘Genética a las Aulas’ workshop.

**Tell us what you thought of the ‘Genetics into the Classroom’ Workshop!**

If you are reading this, it is because you participated in the genetics workshop at the Plan Ceibal STEM Fair, organized by the "Genética a las Aulas" project. This project is an initiative of the Academic Genetics Unit (Faculty of Medicine, UdelaR).

We would love to hear your feedback to improve future editions of the workshop. Completing this questionnaire will take approximately 3–4 minutes, and your comments are invaluable!

Thank you for taking the time to share your experience.

** Indicates a required question*

**You are a teacher of** *

- Primary education
- Secondary education
- Other:

**If you have groups in your charge, please enter the educational institution(s) where you teach** *Your answer*

**Grade level(s) of the group(s) you teach** *

- 1st–9th grade (checkboxes)
- 1st–3rd year upper secondary (EMS)

**What was the topic of the workshop you attended at the Ceibal STEM Fair?**

- Lactose tolerance/intolerance
- Strawberry DNA extraction

**General Workshop Evaluation**

**On a scale of 1 to 5, how would you rate the overall content of the workshop?** 1 (Poor) — 2 — 3 — 4 — 5 (Incredible!)

**How would you rate the clarity of the genetics concepts presented in the workshop?**

- Very clear
- Clear
- Neutral
- Somewhat unclear
- Not clear at all

**Do you consider that the workshop content complements the topics you teach in class?**

- Yes, completely
- Yes, in part
- Not much
- Not at all

**In what ways do you think the workshop experience can enrich your students' scientific education?** *Your answer*

**Do you think this type of hands-on activity can motivate your students toward the study of science?**

- Yes, definitely
- Probably
- I am not sure
- No

**Impact on Teacher Professional Development**

**Do you feel more prepared to teach genetics to your students after the workshop?**

- Strongly agree
- Agree
- Neutral
- Disagree
- Strongly disagree

**How do you think this workshop contributed to your professional development as a teacher?** *Your answer*

**Do you feel more prepared to teach genetics and molecular biology content after the workshop?**

- Yes, much more prepared
- Yes, somewhat more prepared
- Not much
- No, I would like more training

**Do you plan to implement the knowledge and materials from the workshop in your classes?**

- Yes
- No
- I am not sure

**What was the most interesting part of the workshop for you? (Select all that apply; if not listed, please add it under "Other...")**

- Using laboratory materials
- Discussing human genetics
- Learning about research conducted at the Faculty of Medicine
- Learning about the genotype–phenotype relationship
- Discussing real-world applications of the techniques used
- Being able to see and touch DNA with my own hands
- Other:

**Suggestions and Comments**

**Which concepts covered in the workshop do you think are the most confusing or difficult for students to understand? Please share your thoughts.** *Your answer*

**Would you like to learn more about any other specific topic related to genetics?** *Your answer*

**Would you recommend this workshop to other students or colleagues?** 1 (No, not really) — 2 — 3 — 4 — 5 (Yes, definitely!)

**Would you like to participate in future workshops and activities related to genetics?**

- Yes
- No
- I am not sure

**What would you improve in future editions of the workshop?** *Your answer*

**Is there anything else you would like to share about your experience at the workshop?** *Your answer*

**Thank you for sharing your experience!** If you would like to stay informed about the activities of the "Genética a las Aulas" project, follow us on social media @geneticaalasaulas.
