## Supplemental Material 2 for ""Genética a las Aulas": A University-Based Genetics Outreach Program for Schools and Teachers in Uruguay"

**Supplementary Material 2.** Follow-up questionnaire administered to teachers who had previously attended a Genética a las Aulas workshop (April-May 2026).

**Did Genetics Reach the Classroom? Tell Us Your Experience**

*Section 1 of 4*

Some time ago, you participated in a genetics workshop at a Ceibal STEM event. The workshops were created and delivered by the "Genética a las Aulas" project, an initiative of the Academic Genetics Unit (Faculty of Medicine, UdelaR).

Your responses help us understand what happened after the workshop: whether you put it into practice, how your students responded, and what you would need to go further. It takes 4–5 minutes.

**Which workshop did you attend?** *

1. Strawberry DNA extraction
2. Analysis of genetic variants (gel electrophoresis)
3. Both

**In what context was the workshop delivered?** *

1. Ceibal STEM Fair – Canelones 2024
2. Ceibal STEM Fair – Maldonado 2024
3. Ceibal STEM Congress – Lavalleja 2025
4. Ceibal Summer School – Montevideo 2025
5. Campus del Sur – Montevideo 2026
6. Workshop at my educational institution
7. I don't remember
8. Other

**What level do you currently teach?** *

- Integrated Basic Education – 1st and 2nd cycle (Pre-K to 6th grade)
- Integrated Basic Education – 3rd cycle (7th–9th grade / former lower secondary)
- Upper Secondary Education (1st–3rd year / includes secondary and technical bachillerato)
- Teacher Training (IFD / CERP)
- Post-secondary Technical Education (UTU post-bachillerato courses)
- I am not currently teaching

**Since attending the workshop, have you implemented any of the activities or content with your students?** *

- Yes, I implemented the hands-on activity as I learned it
- Yes, I adapted the activity for my classes
- I did not implement the hands-on activity, but I used the conceptual content
- I have not implemented anything yet, but I plan to
- I have not implemented anything and do not plan to

*Section 2 of 4 — On Classroom Implementation*

**If you implemented the hands-on activity: approximately how many students participated in total?**

1. Fewer than 25
2. 25–50
3. 51–100
4. More than 100

**What helped you most in being able to implement the genetics activity (original or adapted) in your classroom?** *(open response)*

**Perceived impact on students:**

**Compared to regular classes, how would you rate the level of enthusiasm or interest you observed in your students during this activity?** * 1 (Same as usual) — 2 — 3 — 4 — 5 (Noticeably higher)

**What types of reactions did you observe? Select all that apply.**

- They asked more questions than in other classes
- They appeared excited or surprised
- They kept talking about the topic outside of class
- They mentioned connections to their own lives or families
- Students who rarely participate became engaged
- I noticed no difference compared to other activities

**Was there any particular reaction you would like to highlight?** *(open response)*

*Section 3 of 4*

**What was the main obstacle to implementing the activity in your classroom (or implementing it more)?**

- Lack of materials or reagents
- Lack of time within the curriculum
- The content does not match my students' level
- Limited confidence in my genetics / molecular biology knowledge
- No obstacles — I was able to implement it without difficulty
- Other:

**Thinking about your students: how do you think this type of activity impacts their interest in science?** * 1 (No impact) — 2 — 3 — 4 — 5 (Very high impact)

*Section 4 of 4 — Impact on Teaching Practice*

**After the workshop, did your confidence in teaching genetics and molecular biology change?**

1. Yes, I feel much more confident
2. Yes, somewhat more confident
3. No change
4. I always felt confident in this area

**Did the workshop connect you with new resources, colleagues, or networks related to science teaching?** *

1. Yes, and I used them / stayed in contact
2. Yes, although I have not used them yet
3. No

**Did you recommend the Genética a las Aulas workshop to a colleague?** *

1. Yes
2. No
3. I did not have the opportunity, but I would

**What would you need to implement these activities more frequently or in greater depth?** *(open response)*

**Would you like us to contact you to participate in future workshops or to receive teaching materials?** *

1. Yes, you may contact me
2. Only to receive materials (no workshops)
3. Not for now

**Thank you for sharing your experience!** If you would like to stay informed about the activities of the "Genética a las Aulas" project, follow us on social media @geneticaalasaulas.
